# Destabilisation of the medial meniscus reveals gonadal status to be the dominant determinant of post-traumatic osteoarthritis severity in the Four Core Genotypes (FCG) mouse model

**DOI:** 10.64898/2026.12.21.775804

**Authors:** Lucie E Bourne, Rachel L Wade, Jennifer Lawson, Ian R Adams, Anna Raper, Colin Farquharson, Carmen Huesa, Katherine A Staines

## Abstract

**Objectives:** Sex differences in osteoarthritis (OA) susceptibility and severity are well established, yet the biological mechanisms underlying these differences remain poorly understood. Here, we used the Four-Core Genotypes (FCG) mouse model in combination with destabilisation of the medial meniscus (DMM), a widely used murine model of post-traumatic knee osteoarthritis, to determine the independent and interacting effects of gonadal (ovaries or testes) and chromosomal (XX or XY) sex on OA development and severity.

**Methods:** XY mice with ovaries (XYO) or testes (XYT), and XX mice with ovaries (XXO) or testes (XXT) underwent DMM at 8-weeks of age. Tissues were collected 8-weeks post-surgery, and histology, micro-computed tomography and serum analysis were conducted.

**Results:** Consistent with previous reports, we found that gonadal sex accounted for most of the sex differences in body weight and hormonal signatures in the FCG mice. DMM surgery significantly increased the severity of articular cartilage lesions in all genotypes (p<0.05), with gonadal sex being the significant source of variation. In the lateral tibia however, lesion severity was further driven by the sex chromosome complement (p<0.05). Similarly, micro-computed tomography showed a significant effect of gonadal sex on the subchondral bone plate volume and thickness in the medial condyle (p<0.05).

**Conclusion:** Together our data establish that gonadal sex contributes to OA pathology, which is mostly independent of chromosomal sex.

## Introduction

Osteoarthritis (OA) is a prevalent musculoskeletal disease, characterised by chronic joint pain, progressive structural deterioration, and ultimately loss of mobility and quality of life. As populations age and rates of obesity rise, the incidence and global burden of OA continues to grow, making it a leading cause of disability worldwide.^1^ Despite substantial societal and economic impact, effective disease-modifying therapies remain unavailable, highlighting the importance of understanding mechanisms that drive susceptibility and progression.

One of the most consistent and yet least understood features of OA is its pronounced sexual dimorphism.^2^ Women represent approximately 60% of individuals with OA globally, and after the age of 50 they are nearly twice as likely as men to develop the disease.^3,4^ This disparity becomes more pronounced in later life, coinciding with the menopausal transition and suggesting a role for sex hormones.^5-7^ However, hormone replacement studies and observational cohorts have produced mixed and often contradictory findings.^8^

At the tissue level, OA is characterised by degeneration of articular cartilage, alterations in subchondral bone, synovial inflammation, and osteophyte formation.^9^ Multiple hypotheses have been proposed to explain the sex differences in these pathologies. Women and men differ in joint biomechanics, gait patterns, muscle strength, and ligament laxity, all of which may influence mechanical loading of the joint.^10^ Anatomical factors, such as differences in pelvic width or tibial alignment, have also been implicated.^2^ In addition, emerging evidence suggests sex differences in pain perception and neuroimmune signalling, which may contribute to differences in symptom severity and disease progression.^11^ However, these factors alone are unlikely to fully account for the substantial divergence in OA risk.

A major challenge in the field is separating the influence of gonadal sex (and its associated hormonal milieu) from those of sex chromosome complement effect (XX vs XY), which can independently affect cellular function through differential expression of sex-linked genes and their impact on, for example, epigenetic regulation and immune responses.^12,13^ The Four-Core Genotype (FCG) mouse model uniquely overcomes this limitation by translocation of the *Syr* gene outside the Y chromosome. In the FCG model, XX and XY mice can be generated with either ovaries (O) or testes (T), allowing independent investigation of hormonal and chromosomal contributions.

Therefore, herein we employed the FCG model in combination with destabilisation of the medial meniscus (DMM), a well-established murine model of post-traumatic OA (PTOA)^9^, to dissect the relative contributions of chromosomal and gonadal sex to OA onset and severity. This ultimately allows us to determine the relative contributions of hormonal influences and intrinsic sex-chromosome-dependent cellular mechanisms to experimental OA. By clarifying these fundamental biological determinants, our work aims to advance our understanding of sex-specific risk factors and ultimately inform more targeted and effective approaches to OA prevention and treatment.

## Methods

### Animals

All mouse studies were approved by the University of Edinburgh Animal Welfare and Ethical Review Board and were conducted under project licenses granted by the UK Home Office (PPLs: PP6398990 & PP5009011). Animal studies were conducted and are reported in line with the ARRIVE guidelines. FCG mice (XYT-B6-Ld) were bred in house at the University of Edinburgh.^14^ Animal genotype (i.e., XX with ovaries or testes (XXO or XXT) or XY with ovaries or tests (XYO or XYT)) was assigned based on genotyping for the *Sry* transgene (primers AGCCCTACAGCCACATGATA and GTCTTGCCTGTATGTGATGG), the *Sry*^*-*^ mutant allele (CTGGAGCTCTACAGTGATGA and CAGTTACCAATCAACACATCAC), and the *Ube1X* and *Ube1Y* genes located on the X and Y chromosome respectively (primers TGGTCTGGACCCAAACGCTGTCCACA and GGCAGCAGCCATCACATAATCCAGATG). Gonadal sex was determined at weaning and confirmed at time of cull by morphology of the external genitalia. Mice were kept in cages (up to 5 per cage of the same gonadal sex). The mice were weighed every 3-4 days and maintained under standard housing conditions with a 12-hour light-dark cycle and had free access to water and food.

### Destabilisation of the medial meniscus

DMM was performed on the left knee joint of 8-week-old FCG mice under isofluorane-induced anaesthesia (n=5-6/group).^15,16^ Sham surgery was not performed on the right contralateral knee of the animals based upon animal welfare grounds in keeping with the 3Rs.^17^ Animals were provided temporary analgesia (buprenorphine 0.1 mg/kg) before surgery and monitored daily, allowed to move freely in cages and provided free access to food, water and environmental enrichment. At endpoint (8-weeks post-surgery), the mice were euthanised via intra-cardiac puncture exsanguination under anaesthesia and bloods were collected. Legs were dissected, fixed in 10% neutral buffered formalin for 48 hours at 4°C, and then stored in 70% ethanol.

### Serum assays

Blood was centrifuged at 1,000 × g for 10 minutes to obtain the serum fraction. Serum was aliquoted and snap-frozen in liquid nitrogen until analysis. Serum levels of cross-linked C-telopeptide of type II collagen (CTX-II), a marker of cartilage degradation, were measured using a mouse CTX-II ELISA kit (Abbexa, UK) according to the manufacturer’s instructions.

For hormone analysis, serum was extracted with acetonitrile (Sigma, UK) at a 2:3 ratio and centrifuged at 17,000 × g for 5 minutes. The resulting supernatant was collected and dried using a SpeedVac concentrator. Hormone concentrations were determined using a MAGPIX multiplex assay (Merck, UK) containing estradiol-17β, progesterone, testosterone, and cortisol analytes, according to the manufacturer’s instructions. Samples were analysed using a Bio-Plex 200 instrument (BioRad, UK).

### Histology

Left and right knee joints were decalcified in 10% ethylenediaminetetraacetic acid (EDTA) at 4°C for 14 days prior to being processed for paraffin wax embedding. Serial coronal sections of 6 µm thickness were cut throughout each knee joint, with every fourth slide (approximately 6 sections per joint) stained with Safranin-O (0.5% w/v in dH_2_0) and counterstained with Fast Green (0.2% w/v in dH_2_0).^18^

Histological evaluation of the severity of OA was conducted blindly using the OARSI scoring system by two independent scorers (LEB & CH).^19^ Maximum and mean scores were recorded for each condyle (medial tibial plateau (MTP), the medial femoral condyle (MFC), the lateral tibial plateau (LTP) and lateral femoral condyle (LFC). Agreement between observers was evaluated using a two-way mixed-effects, absolute-agreement, single-measurement intraclass correlation coefficient (ICC), with Bland-Altman analysis used to assess systematic bias and limits of agreement. Inter-observer reliability was good, with an overall ICC of 0.844 based on total OARSI scores from 46 samples.^20^ Further, scores for pannus formation, thickening of the synovial membrane (synovial hyperplasia), and sub-synovial hyperplasia, were generated for all the sections evaluated and expressed as the average of summed scores.^21^

### Micro-computed tomography (micro-CT)

Whole leg scans were performed using a NeoScan N80 microtomograph (Wonderful Scientific, UK). Tomographic scans (200 µA, 0.5 mm aluminium filter, 0.6° rotation angle) were acquired with a voxel size of 7 µm (67 kV). The projection images were reconstructed using NeoScan software (version 3.2.1). Each dataset was orientated and aligned in DataViewer (Bruker, version 1.5.2). Region of interest segmentation was performed in CTAn software (Bruker, version: 1.15.4). 3D analysis of the tibial subchondral bone plate (SCP) and subchondral trabecular bone was conducted.^22^

### Principal component analysis

Principal component analysis (PCA) was performed in R using the prcomp() function to explore patterns of variation between experimental groups across all measured parameters. Missing values were replaced with the corresponding variable mean, and data were mean-centred and scaled to unit variance. The first two principal components were visualised using ggplot2.

### Statistical analysis

Analyses were performed using GraphPad Prism software (version 10.1.2). For body weights and serum analyses, a two-way ANOVA followed by Tukey’s post hoc analysis was used to test for significance between genotypes. In articular cartilage and subchondral bone analyses, a three-way ANOVA with Sidaks multiple comparisons was used. Results are presented as the mean ± standard error of the mean (SEM). Additional statistics are indicated in the figure legends.

## Results

Gonadal sex induced a significant effect on body weight gain, regardless of chromosomal sex 8-weeks post DMM surgery, with XXT and XYT gaining more weight that XXO and XYO (p<0.01, Figure 1A & B). No significant effect of chromosomal sex was found. This was accompanied by expected hormonal changes in estradiol 17β and testosterone with two-way ANOVA analyses showing a significant effect of gonadal sex on these core hormones (Figure 1C&D, p<0.05). The stress hormone, cortisol, was significantly higher in the ovaries groups (Figure 1E, p<0.05), likely due to the greater hypothalamic-pituitary-adrenal axis response to acute stressors already shown in female mice.^23^ Progesterone was significantly higher in XXO mice compared to XXT (p<0.05) and XYT (p<0.05) mice, however no significant effects of gonadal or chromosomal sex on progesterone were observed with two-way ANOVA analysis (Figure 1F).

**Figure 1.**
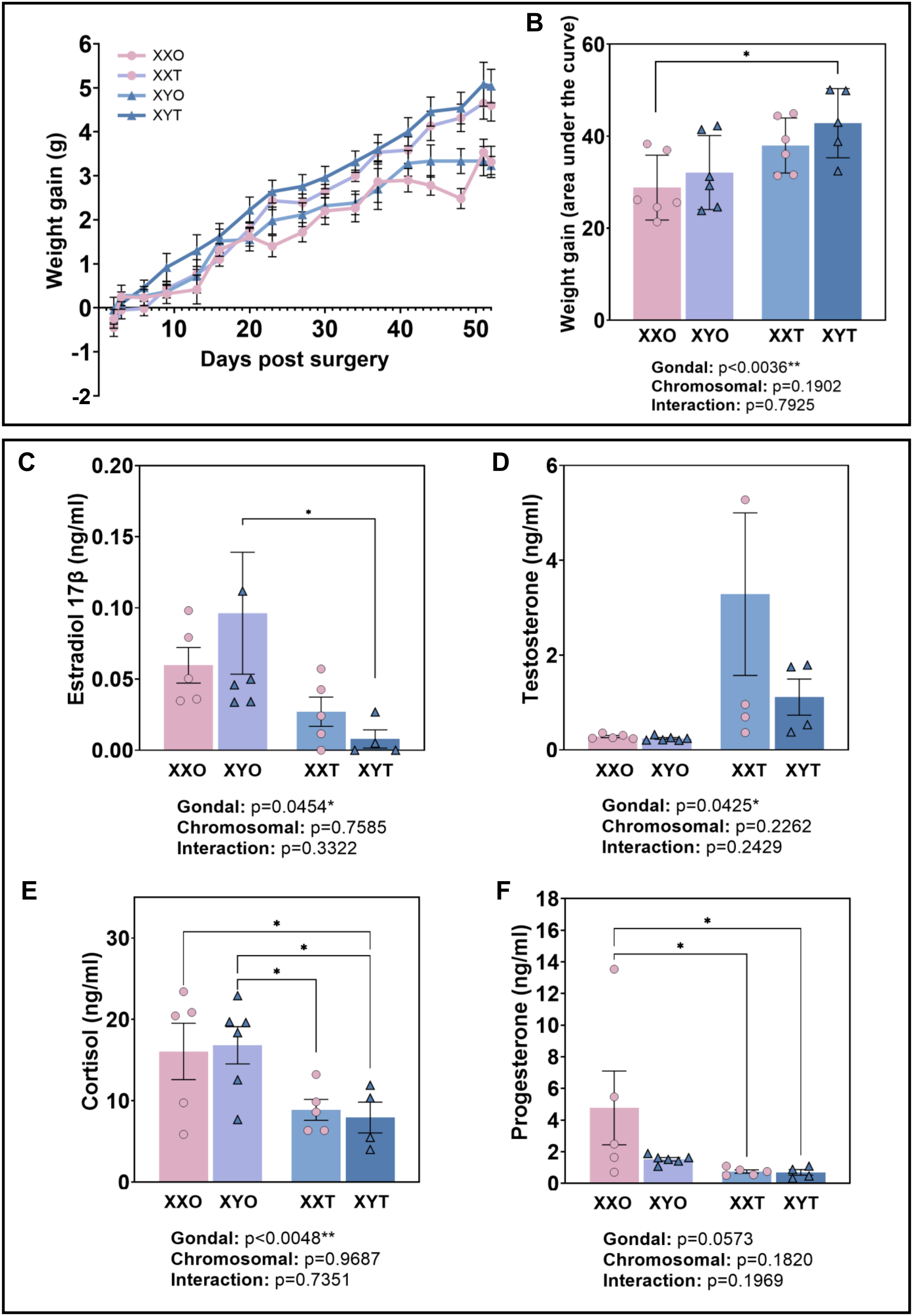
Effect of gonadal and chromosomal sex on **(A)** total body weight gain over the experimental period and **(B)** area under the curve. Concentrations of **(C)** Estradiol 17β (ng/ml), **(D)** Testosterone (ng/ml), **(E)** Cortisol (ng/ml), and **(F)** Progesterone (ng/ml) in XXO, XYO, XXT and XYT mice. Data were analysed using Two-way ANOVA and expressed as mean ± SEM, with points showing individual animals (n=4-5/genotype). p<0.05^*^, p<0.01^**^.

Cartilage damage was assessed histologically utilising the OARSI scoring system on each condyle of the DMM operated joint and compared to the non-operated contralateral knee joint (Figure 2A-E). In all four joint compartments (medial tibial plateau, medial femoral plateau, lateral tibial plateau, lateral femoral plateau), there was a significant effect of surgery (p<0.001). This was particularly apparent in the medial aspect of the joint in which significant differences were observed between DMM and non-operated contralateral joints in all genotypes (p<0.05, Figure 2B&C). In the tibia, three-way ANOVA indicated a significant effect of gonadal sex in both the medial and lateral plateaus (Figure 2B&D; p<0.05). This was not however observed in the femur (Figure 2C&E). Most interestingly, in the lateral tibia we further report a chromosomal effect (Figure 2D; p<0.05). Serum levels of CTX-II were increased in gonadal males when compared to gonadal females, with a significant effect of gonadal sex observed (p<0.01; Figure 2F). Histological joint inflammation scores were low, yet significantly higher with surgery in all genotypes (p<0.0001, Figure 2G).

**Figure 2.**
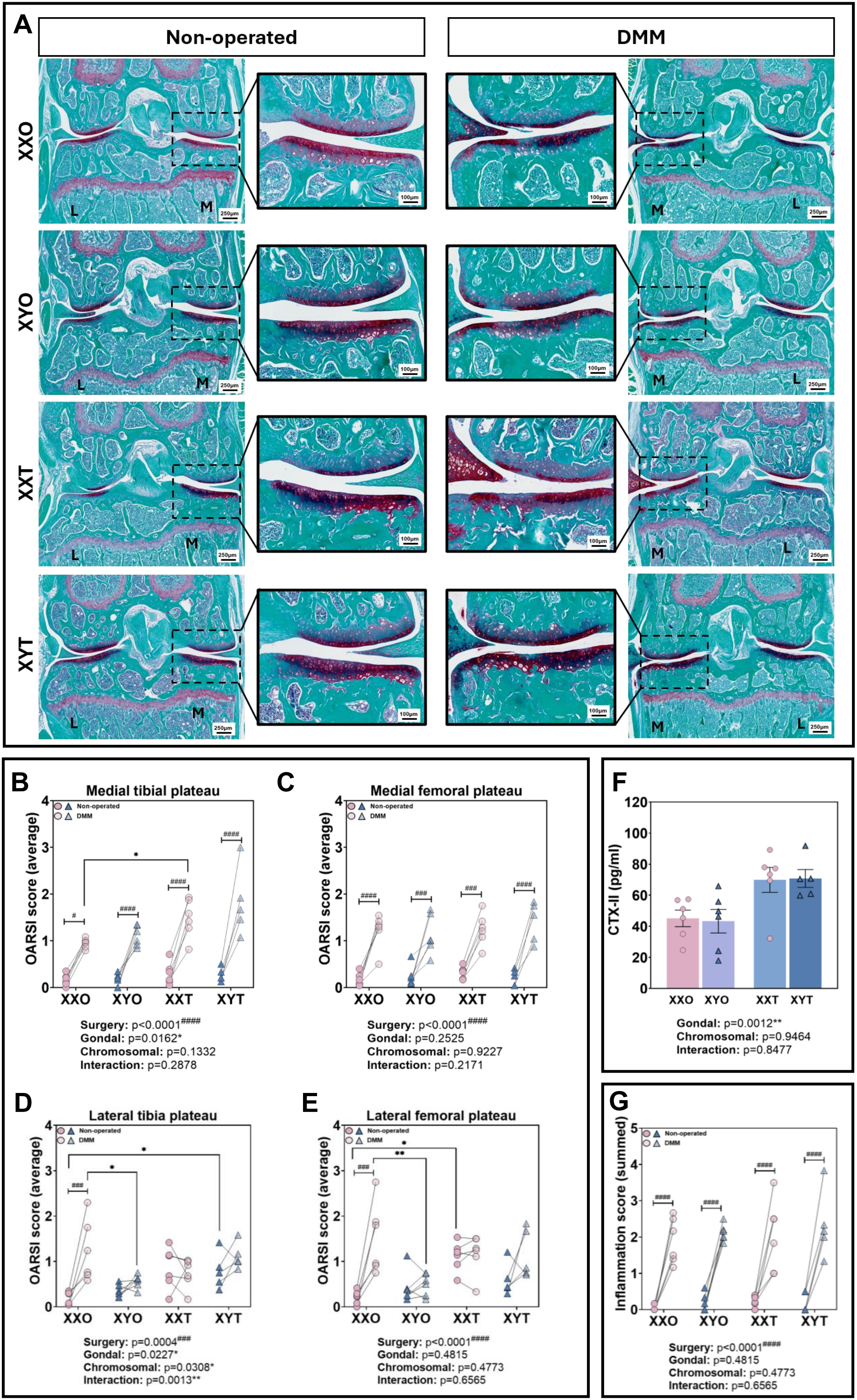
Effect of gonadal and chromosomal sex on cartilage damage with DMM. **(A)** Representative histology images from non-operated and DMM XXO, XYO, XXT and XYT joints. Scale bar = 250 µm and 100 µm in insert. Average OARSI scoring of the: **(B)** medial tibial plateau, **(C)** medial femoral plateau, **(D)** lateral tibial plateau, and **(E)** lateral femoral plateau. **(F)** Serum CTX-II concentrations. **(G)** Histological summed joint inflammation score. Data for **B-E** & **G** were analysed using Three-way ANOVA and expressed as mean ± SEM, with points showing individual animals. p<0.05^*^, p<0.01^**^, show gonadal and chromosomal effects. p<0.05^#^, p<0.001^###^, p<0.0001^####^ show surgery effects. Data for **F** were analysed using Two-way ANOVA and expressed as mean ± SEM, with points showing individual animals. p<0.05^*^, p<0.001^**^.

Micro-CT analysis of the tibial SCP revealed DMM significantly increased the medial SCP bone volume in all genotypes (p<0.01, Figure 3A). However, this effect was not observed in the lateral SCP bone volume, and similarly, no effect on SCP thickness was observed in either condyle with DMM (Figure 3B-D). Three-way ANOVA demonstrated significant main effects of surgery and gonadal sex in the medial and lateral SCP bone volumes and medial SCP thickness (Figure 3). No effects of chromosomal sex were observed (Figure 3). Additional statistical analyses are included in Suppl. Table 1. Similar trends were found in the trabecular bone compartment (Suppl. Figure 1).

**Figure 3.**
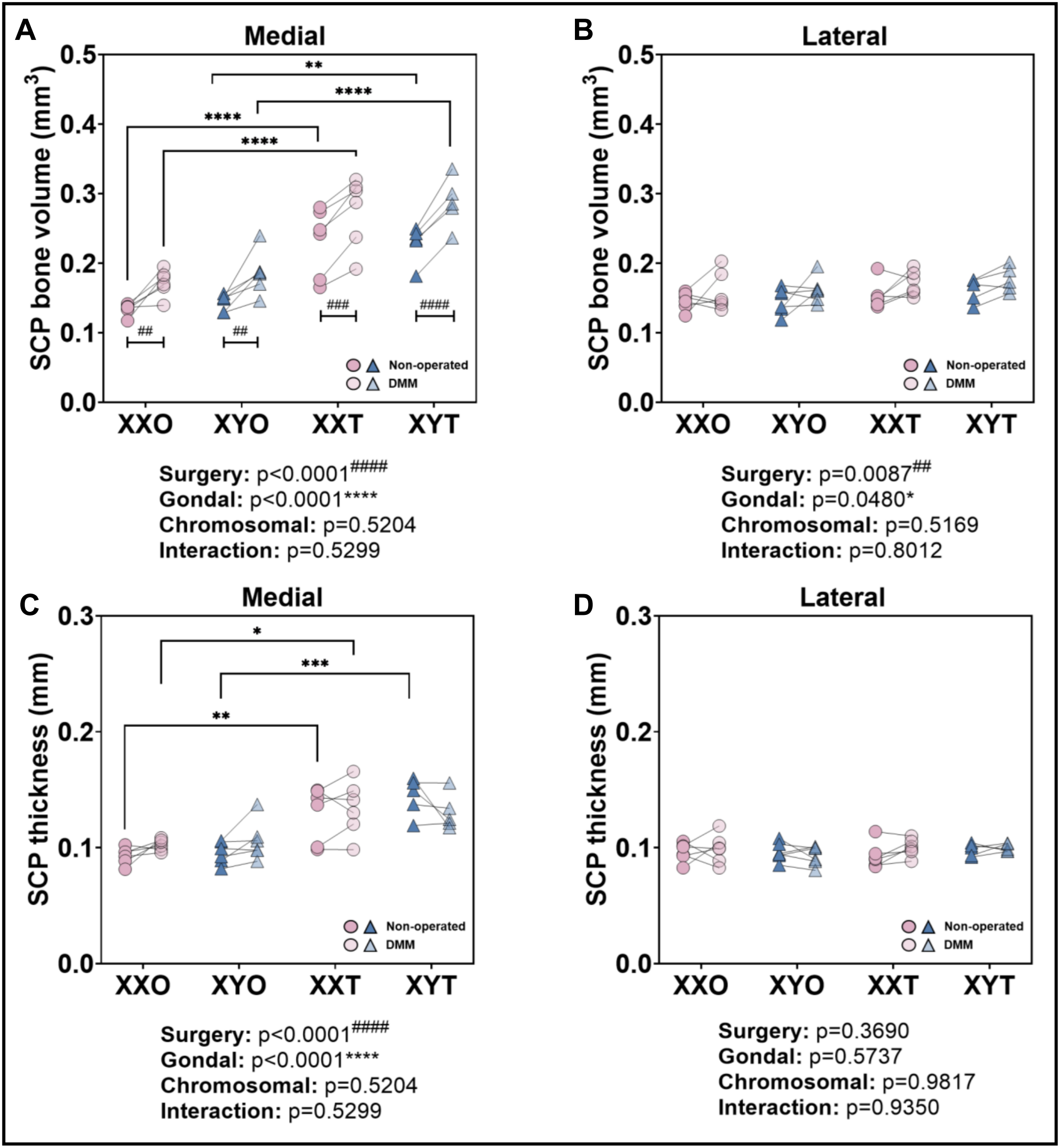
Micro-CT analysis of the subchondral bone plate (SCP) in FCG mice. **(A)** Medial SCP bone volume (mm^3^), **(B)** Lateral SCP bone volume (mm^3^), **(C)** Medial SCP thickness (mm) and **(D)** Lateral SCP thickness (mm). Data were analysed using Three-way ANOVA and expressed as mean ± SEM, with points showing individual animals. p<0.05^*^, p<0.01^**^, p<0.001^***^, p<0.0001^****^ show gonadal effects. p<0.01^##^, p<0.001^###^ show surgery effects.

To further interrogate gonadal contributions to the overall OA phenotype, principal component analysis was applied to all hormonal, bone and cartilage parameters herein (Figure 4). PC1 accounted for 26.9% of the total variance and clearly differentiated the parameters based on gonadal sex, while no clear separation was observed according to sex chromosome complement within either gonadal group.

**Figure 4.**
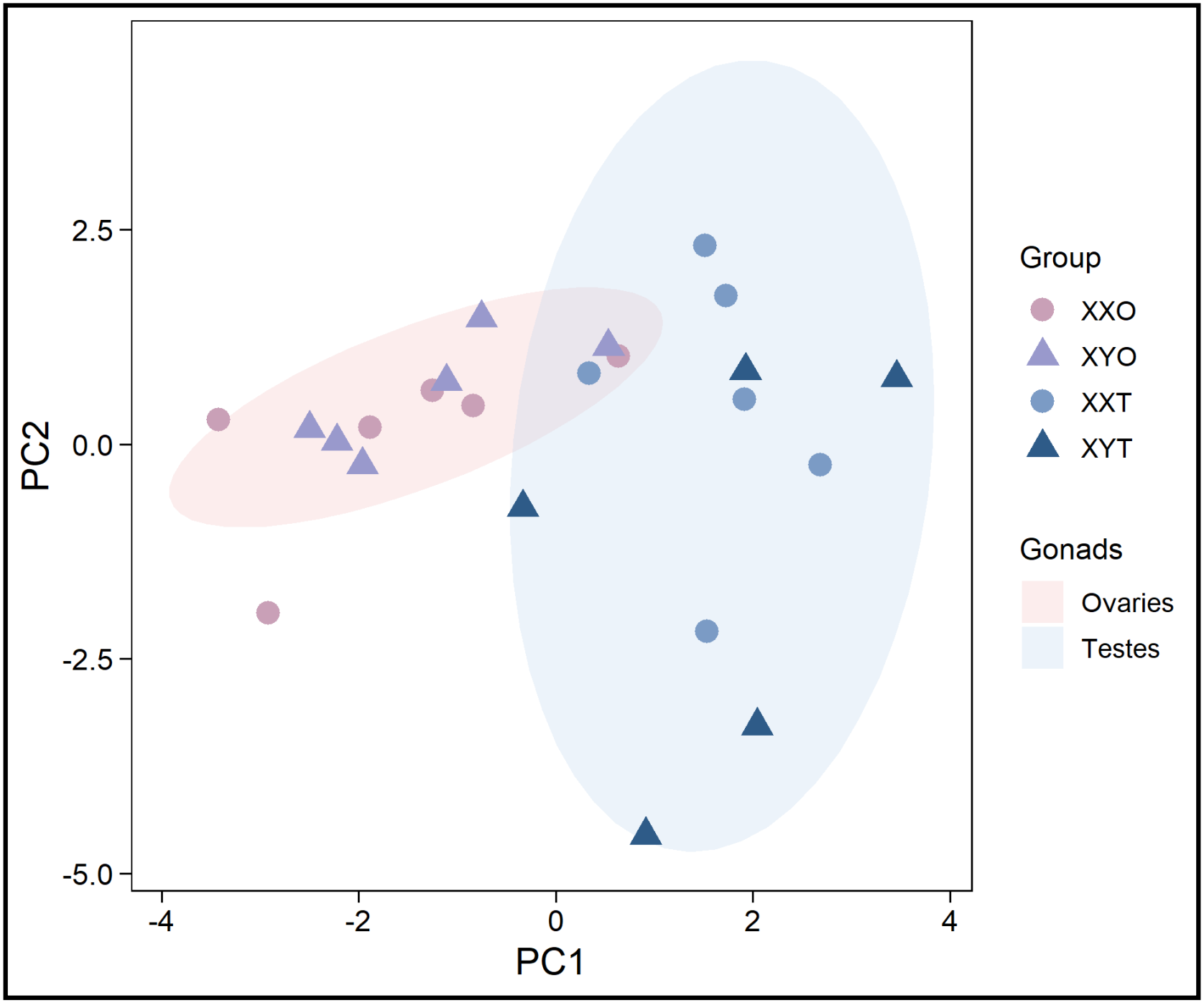
Principal component analysis of experimental measurements. Shaded ellipses represent the 95% confidence regions for animals with ovaries or testes.

## Discussion

Using the FCG model, we sought to distinguish the contribution of gonadal sex and sex chromosomes to OA progression following DMM. The use of the FCG model is a major strength of this study. They provide a unique opportunity to uncouple the contributions of gonadal sex and sex chromosome complement, a distinction that is not possible in conventional male-female comparisons. Together, our data found that gonadal status was the dominant determinant of PTOA severity across our structural and tissue-level outcomes, with limited sex chromosome-dependent effects observed.

Sex differences in OA are well recognised with women being more greatly affected.^24^ However, whilst it is unclear as to the underlying reasons for this, it is thought it could be related to sex-specific differences in joint anatomy, altered biomechanics, pain perception, or the influence of sex hormones.^2,10,11,24-26^ Animal models of OA have provided valuable insights into OA initiation and progression, as many recapitulate key features of human pathology.^9^ However, studies in murine models have highlighted an important discrepancy with the clinical situation. In contrast to the higher prevalence and severity of OA observed in women, female mice generally exhibit less joint degeneration than males in post-traumatic OA models, including DMM, across multiple strains.^27-30^ Although ovariectomy (OVX) increases articular cartilage lesion severity in female C57BL/6 mice following DMM compared with sham-operated controls, disease severity still remains lower than that observed in male mice.^28^ Further, orchiectomy led to significantly less severe OA than control males.^28^ This therefore warranted our investigation into the potential reasons for this using the FCG model.

Collectively, our findings demonstrate that gonadal phenotype is a stronger determinant of DMM-induced OA severity than sex chromosome complement in this model, consistent with an important contribution of gonadal hormone-dependent mechanisms. In women, OA is more prevalent after menopause.^31^ Additionally, epidemiological associations between later age at menarche, longer breastfeeding, use of hormone replacement therapy or oral contraceptives, and higher risk of total knee replacement arthroplasty were found in a population-based cohort of postmenopausal Korean women.^32^ This raises important questions about the translational relevance of commonly used preclinical models, as reproductively intact female mice do not reflect the altered hormonal environment associated with menopause. Consequently, the mechanisms driving OA in these models may differ from those contributing to disease in postmenopausal women.

Sex hormones are also important regulators of both articular cartilage homeostasis and subchondral bone remodelling and may therefore contribute to sex-dependent differences in OA susceptibility and progression. Oestrogen exerts profound effects on skeletal homeostasis through two main receptors, ERα and ERβ, both of which are expressed by articular chondrocytes.^33^ Oestrogen generally exerts chondroprotective effects by maintaining extracellular matrix integrity and suppressing catabolic signalling.^34-36^ In the subchondral bone, oestrogen has direct effects on osteoclasts, osteoblasts and osteocytes resulting in the inhibition of bone remodelling.^37^ Further, in both tissues, mechanical loading is known to influence the expression patterns of ERα and Erβ.^38-40^ This therefore may explain why mice with ovaries in our model (XXO and XYO) showed less severe OA compared to those with testes (XXT and XYT). Similarly, androgens influence both chondrocyte function and bone remodelling, with orchiectomy decreasing OA severity.^28,41,42^ Importantly, hormonal influences may differ between cartilage and subchondral bone and vary according to disease stage. One limitation of the DMM model is that it is carried out in young adult mice, rather than older mice showing hormonal decline, which would be more in line with the human clinical situation. Our observations suggest that gonadal sex may influence OA through multiple tissue-specific mechanisms, potentially explaining differences in cartilage degeneration and subchondral bone responses following joint injury.

The DMM model is characterised by relatively mild synovial inflammation, although inflammatory changes can persist throughout disease progression.^43^ Consistent with this, our study demonstrated low synovial inflammation scores, with no significant differences between sex groups. Although the X chromosome contains several genes involved in immune regulation and sex-associated differences in inflammatory responses^44^, our findings suggest that neither gonadal sex nor sex chromosome complement significantly influenced the severity of histologically detectable synovial inflammation in this model at this timepoint.

We found that XX and XY chromosome complements exerted limited effects on OA pathology following DMM. This contrasts with other studies using the FCG mouse in which chromosome-dependent effects have been observed. For example, in the musculoskeletal system, Ramirez et al., concluded that skeletal sexual dimorphism arises from the combined actions of gonadal hormones and sex chromosomes, with gonadal sex playing a dominant role in some traits and chromosome complement contributing independently to others.^45^ Further, their findings showed that the effects of sex chromosomes became more evident as the animals reached peak bone mass.^45^ A direct role for sex chromosomes has further been shown in ageing FCG mice, with sex chromosomes exerting greater influence on bone and muscle mass, while gonadal sex has a stronger effect on bone architecture, strength-related parameters and muscle size^46^. Herein we only found a significant interaction of sex chromosomes with OARSI scoring of articular cartilage lesions in the lateral tibia. This site-specific effect may indirectly reflect the previously reported influence of sex chromosome complement on muscle mass in the FCG model, which could alter joint biomechanics and susceptibility to cartilage damage.^45^ Several explanations may account for the limited sex chromosome effects we observed. These effects may be genuinely small in OA, restricted to specific tissues which were not examined in this study or masked by the dominant influence of sex hormones. Alternatively, chromosome-dependent differences may have been difficult to detect because larger cohorts are needed. Alternatively, chromosome-dependent effects may be context-dependent or become apparent at different stages of disease progression, which may not have been captured at the timepoint examined. Finally, it is understood that the sex chromosome content evolves relatively rapidly and it is therefore possible that the FCG mouse model may not fully capture some sex chromosome differences present in humans.^14^

In summary, use of the FCG model demonstrated that gonadal sex is the predominant determinant of OA progression following DMM, whereas sex chromosome complement exerts comparatively minor effects. However, the FCG model does not identify the specific hormonal or molecular mechanisms responsible for the observed sex differences. Further, it is unclear whether the changes observed here are representative of OA in general or limited to DMM as a model of post traumatic OA in mice. Future studies could include the use of other models of OA including mechanical loading and naturally occurring.^9^ These findings highlight the importance of hormonal regulation in post-traumatic OA and suggest that sex-specific biological mechanisms should be considered when developing interventions aimed at modifying disease progression.

## Acknowledgements

The authors would like to thank Dr James Turner (The Francis Crick Institute) and Dr Laura Lettice (University of Edinburgh) for providing the FCG mice. We would also like to thank John Tomlins and Morwenna Muir at the IGC Bioresearch & Veterinary Services (BVS) Unit at the University of Edinburgh for assistance with the care of the animals in this study. We are also thankful to the Histology SRF at the University of Liverpool, Gemma Charlesworth and Amanda Prior, for their technical assistance. For the purpose of open access, the authors have applied a Creative Commons Attribution (CC-BY) license to any Author Accepted Manuscript version arising from this submission.

## Author Contributions

Study conception and design: LEB, IRA, CF, CH, KAS; Acquisition of data: LEB, RLW, JL, AR, CH; Analysis and interpretation of data: LEB, CH, KAS; Drafting and revising the article: all authors; Final approval of the article: all authors

## Figure legends

**Suppl. Figure 1.**
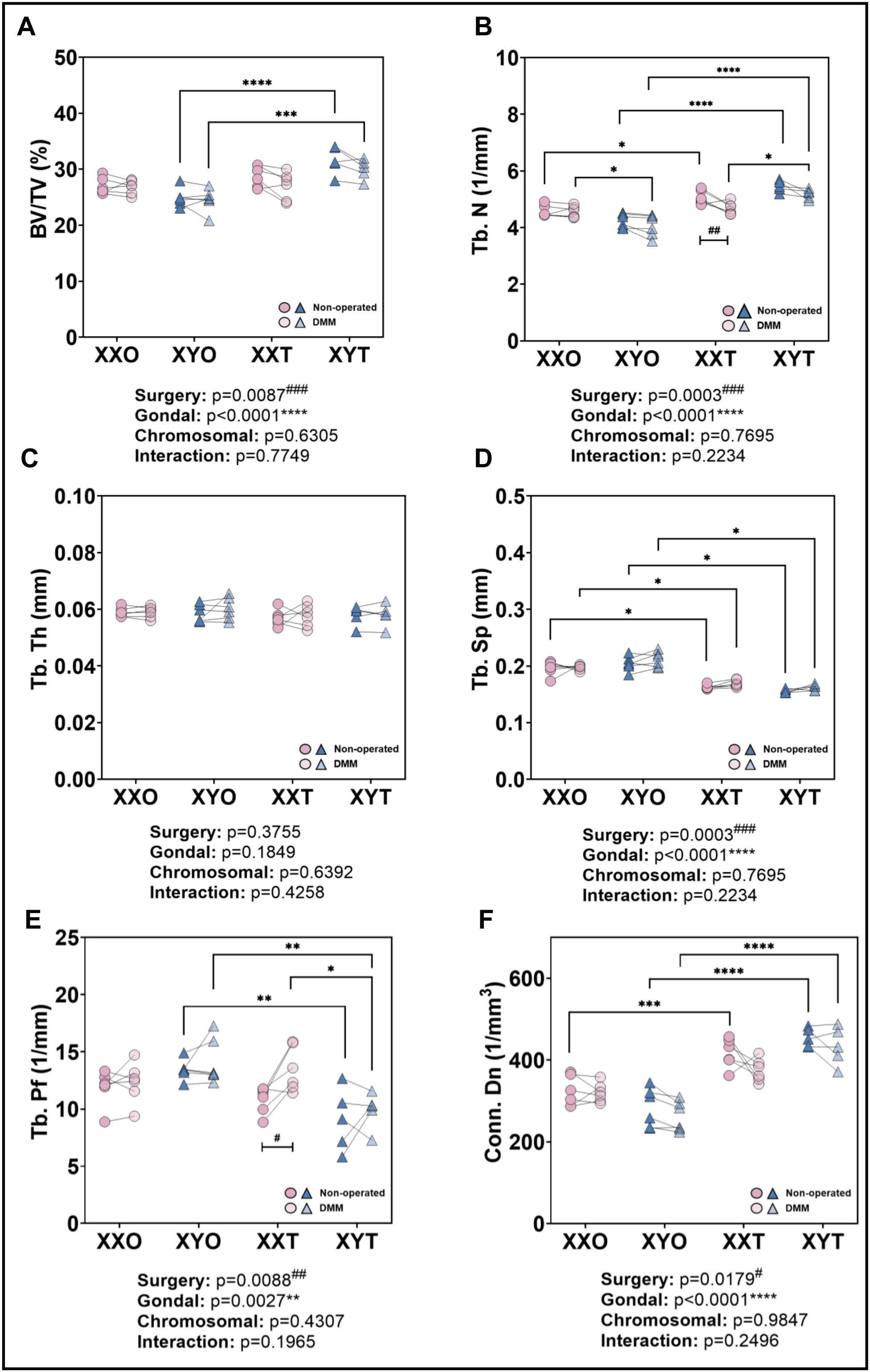
Micro-CT analysis of the trabecular in FCG mice. **(A)** Bone volume / tissue volume (%), **(B)** Trabecular number (1/mm), **(C)** Trabecular thickness (mm), **(D)** Trabecular separation (mm), **(E)** Trabecular pattern factor (1/mm), **(F)** Connectivity Density (1/mm^2^). Data were analysed using Three-way ANOVA and expressed as mean ± SEM, with points showing individual animals. p<0.05^*^, p<0.01^**^, p<0.001^***^, p<0.0001^****^ show gonadal effects. p<0.05^#^, p<0.01^##^ show surgery effects.

**Suppl. Table 1.** Table of Three-way ANOVA statistical analysis for all micro-CT and histology scoring.

|  | **Source of Variation** | **p value** |  |  | **Source of Variation** | **p value** |  |  | **Source of Variation** | **p value** |  |
|---|---|---|---|---|---|---|---|---|---|---|---|
| MTP OARSI score | Surgery | <0.0001 | **** | MFP OARSI score | Surgery | <0.0001 | **** | LTP OARSI score | Surgery | 0.0023 | ** |
|  | Gondal | 0.0162 | * |  | Gondal | 0.2525 | ns |  | Gondal | 0.0181 | * |
|  | Chromosomal | 0.1332 | ns |  | Chromosomal | 0.9227 | ns |  | Chromosomal | 0.7048 | ns |
|  | Surgery x Gonadal | 0.0551 | ns |  | Surgery x Gonadal | 0.6036 | ns |  | Surgery x Gonadal | 0.0206 | * |
|  | Surgery x Chromosomal | 0.0854 | ns |  | Surgery x Chromosomal | 0.7556 | ns |  | Surgery x Chromosomal | 0.369 | ns |
|  | Gonadal x Chromosomal | 0.287 | ns |  | Gonadal x Chromosomal | 0.8218 | ns |  | Gonadal x Chromosomal | 0.0883 | ns |
|  | Surgery x Gonadal x Chromosomal | 0.2878 | ns |  | Surgery x Gonadal x Chromosomal | 0.2171 | ns |  | Surgery x Gonadal x Chromosomal | 0.0066 | ** |
| LFP OARSI score | Surgery | 0.0004 | *** | Inflammation score | Surgery | <0.0001 | **** | SCP medial bone vol. | Surgery | <0.0001 | **** |
|  | Gondal | 0.0227 | * |  | Gondal | 0.393 | ns |  | Gondal | <0.0001 | **** |
|  | Chromosomal | 0.0308 | * |  | Chromosomal | 0.395 | ns |  | Chromosomal | 0.5204 | ns |
|  | Surgery x Gonadal | 0.1195 | ns |  | Surgery x Gonadal | 0.8158 | ns |  | Surgery x Gonadal | 0.2085 | ns |
|  | Surgery x Chromosomal | 0.1384 | ns |  | Surgery x Chromosomal | 0.516 | ns |  | Surgery x Chromosomal | 0.3163 | ns |
|  | Gonadal x Chromosomal | 0.6252 | ns |  | Gonadal x Chromosomal | 0.8421 | ns |  | Gonadal x Chromosomal | 0.785 | ns |
|  | Surgery x Gonadal x Chromosomal | 0.0013 | ** |  | Surgery x Gonadal x Chromosomal | 0.6565 | ns |  | Surgery x Gonadal x Chromosomal | 0.5299 | ns |
| SCP lateral bone vol. | Surgery | 0.0087 | ** | SCP medial thickness | Surgery | 0.3751 | ns | SCP lateral thickness | Surgery | 0.369 | ns |
|  | Gondal | 0.048 | * |  | Gondal | <0.0001 | **** |  | Gondal | 0.5737 | ns |
|  | Chromosomal | 0.5169 | ns |  | Chromosomal | 0.4804 | ns |  | Chromosomal | 0.9817 | ns |
|  | Surgery x Gonadal | 0.8168 | ns |  | Surgery x Gonadal | 0.0252 | * |  | Surgery x Gonadal | 0.3024 | ns |
|  | Surgery x Chromosomal | 0.9822 | ns |  | Surgery x Chromosomal | 0.1624 | ns |  | Surgery x Chromosomal | 0.217 | ns |
|  | Gonadal x Chromosomal | 0.6534 | ns |  | Gonadal x Chromosomal | 0.84 | ns |  | Gonadal x Chromosomal | 0.3651 | ns |
|  | Surgery x Gonadal x Chromosomal | 0.8012 | ns |  | Surgery x Gonadal x Chromosomal | 0.1327 | ns |  | Surgery x Gonadal x Chromosomal | 0.935 | ns |
| Trab. BV/TV | Surgery | 0.0087 | ** | Trab. number | Surgery | 0.0003 | *** | Trab. thickness | Surgery | 0.3755 | ns |
|  | Gondal | <0.0001 | **** |  | Gondal | <0.0001 | **** |  | Gondal | 0.1849 | ns |
|  | Chromosomal | 0.6305 | ns |  | Chromosomal | 0.7695 | ns |  | Chromosomal | 0.6392 | ns |
|  | Surgery x Gonadal | 0.0439 | * |  | Surgery x Gonadal | 0.0283 | * |  | Surgery x Gonadal | 0.7783 | ns |
|  | Surgery x Chromosomal | 0.9895 | ns |  | Surgery x Chromosomal | 0.8518 | ns |  | Surgery x Chromosomal | 0.7518 | ns |
|  | Gonadal x Chromosomal | 0.0023 | ** |  | Gonadal x Chromosomal | 0.0001 | *** |  | Gonadal x Chromosomal | 0.9928 | ns |
|  | Surgery x Gonadal x Chromosomal | 0.7749 | ns |  | Surgery x Gonadal x Chromosomal | 0.2234 | ns |  | Surgery x Gonadal x Chromosomal | 0.4258 | ns |
| Trab. Separation | Surgery | 0.031 | * | Trab. Pattern Factor | Surgery | 0.0088 | ** | Trab. Conn. Density | Surgery | 0.0179 | * |
|  | Gondal | <0.0001 | **** |  | Gondal | 0.0027 | ** |  | Gondal | <0.0001 | **** |
|  | Chromosomal | 0.4519 | ns |  | Chromosomal | 0.4307 | ns |  | Chromosomal | 0.9847 | ns |
|  | Surgery x Gonadal | 0.5791 | ns |  | Surgery x Gonadal | 0.1493 | ns |  | Surgery x Gonadal | 0.2634 | ns |
|  | Surgery x Chromosomal | 0.5633 | ns |  | Surgery x Chromosomal | 0.3159 | ns |  | Surgery x Chromosomal | 0.9122 | ns |
|  | Gonadal x Chromosomal | 0.0051 | ** |  | Gonadal x Chromosomal | 0.0022 | ** |  | Gonadal x Chromosomal | 0.0009 | *** |
|  | Surgery x Gonadal x Chromosomal | 0.5462 | ns |  | Surgery x Gonadal x Chromosomal | 0.1965 | ns |  | Surgery x Gonadal x Chromosomal | 0.2496 | ns |

